# Cross-Matrix identification of Non-Invasive Prognostic Biomarkers for Post Menopausal Osteoporosis

**DOI:** 10.64898/2026.12.14.773772

**Authors:** Priyanca Ahlawat, Neha Sharma, Swati Rajput, Bhavuk Garg, Vikrant Manhas, Sahil Batra, Pradyumna K. Mishra, Jaswinder Singh Maras, Rupesh K. Srivastava

**Affiliations:** Translational Immunology, Osteoimmunology & Immunoporosis Lab (TIOIL), An ICMR Collaborating Centre for Excellence on Bone Health (ICMR-CCoE), Department of Biotechnology, All India Institute of Medical Sciences (AIIMS), New Delhi-110029, India; Department of Molecular and Cellular Medicine, Institute of Liver and Biliary Sciences (ILBS), New Delhi, India; Department of Endocrinology, All India Institute of Medical Sciences (AIIMS), New Delhi-110029, India; Department of Orthopaedics, All India Institute of Medical Sciences (AIIMS), New Delhi-110029, India; Department of Molecular Biology, ICMR-National Institute for Research in Environmental Health (NIREH), Bhopal, MP, 462001, India

**Keywords:** Postmenopausal Osteoporosis, Postmenopausal Osteopenia, Non-invasive biomarker, Urine, Nails, Faeces, Plasma, Metabolomics

## Abstract

**Background:** Postmenopausal Osteoporosis incidences are on the rise globally. Impending risk of radiation exposure, poor population coverage, and affordability highlights the need of novel, sensitive, and reliable non-invasive clinically relevant diagnostic tool.

**Methods:** Untargeted LC–MS metabolomics was performed in three non-invasive biological samples (nails, faeces and urine) matched for 45 postmenopausal women (Control =12; Osteopenia =16; Osteoporosis=17). Cross-matrix integration was employed to identify consistently altered metabolites and were subsequently assessed in external cohort of 125 postmenopausal women (Control=20; Osteopenia=41, Osteoporosis=64) using plasma as a fourth matrix. Diagnostic performance was evaluated using probability of detection, AUROC analysis, Shapley Additive Explanations and ridge-penalised logistic regression.

**Results:** Metabolomic profiling showed distinct alterations in all three (nails, faeces and urine) non-invasive matrices (p<0.05). In nails, 54 metabolites were up- and 64 were down regulated in postmenopausal osteoporosis versus controls, and 55 were up- and 74 were downregulated in postmenopausal osteoporosis versus postmenopausal osteopenia (FC>1.5, p<0.05). Faeces showed 189 metabolites up- and 113 downregulated whereas 299 up- and 93 downregulated, while urine showed 483 up- and 141 downregulated, and 484 up- and 176 downregulated metabolites (FC>1.5, p<0.05) when postmenopausal osteoporosis was compared to controls or postmenopausal osteopenia respectively (p<0.05). Upon cross-matrix metabolic profile integration, commonly upregulated eight metabolites were (E)-glutaconate, heptanoic acid, palmitoyl carnitine, 2-hydroxysebacic acid, 2,3-epoxysqualene, 9-oxononanoic acid, N-linoleoyl glutamine, and vitamin K1-epoxide (p<0.05). Associated pathways included fatty acid oxidation, cholesterol biosynthesis, tryptophan and lysine catabolism and eicosanoid signaling (p<0.05). Of these, seven were significantly upregulated in plasma validation cohort (FC>1.5, p<0.05). Among three matrices, urine demonstrated highest diagnostic probability (AUC∼0.99). Urinary (E)-glutaconate, heptanoic acid and palmitoyl carnitine successfully predicted femur bone deterioration, probability of 10-year hip fracture risk as well as 10-year major osteoporotic fracture risk with highest predictive R² of 0.26.

**Conclusion:** The integrated metabolomics across four matrices (nails, plasma, urine and faeces) identified robust and generalizable biomarkers with cross-matrix stability in PMO. Among all, urine emerged as the strongest predictor of post-menopausal osteoporosis with (E)-glutaconate, heptanoic acid and palmitoyl carnitine demonstrating highest association with femoral bone deterioration, probability of 10-year hip-fracture and major osteoporotic fracture risks. Conclusively, the present study highlights the utility of multi-matrix metabolomics for non-invasive biomarker discovery as well as fracture risk assessment in PMO.

**Graphical Abstract:** 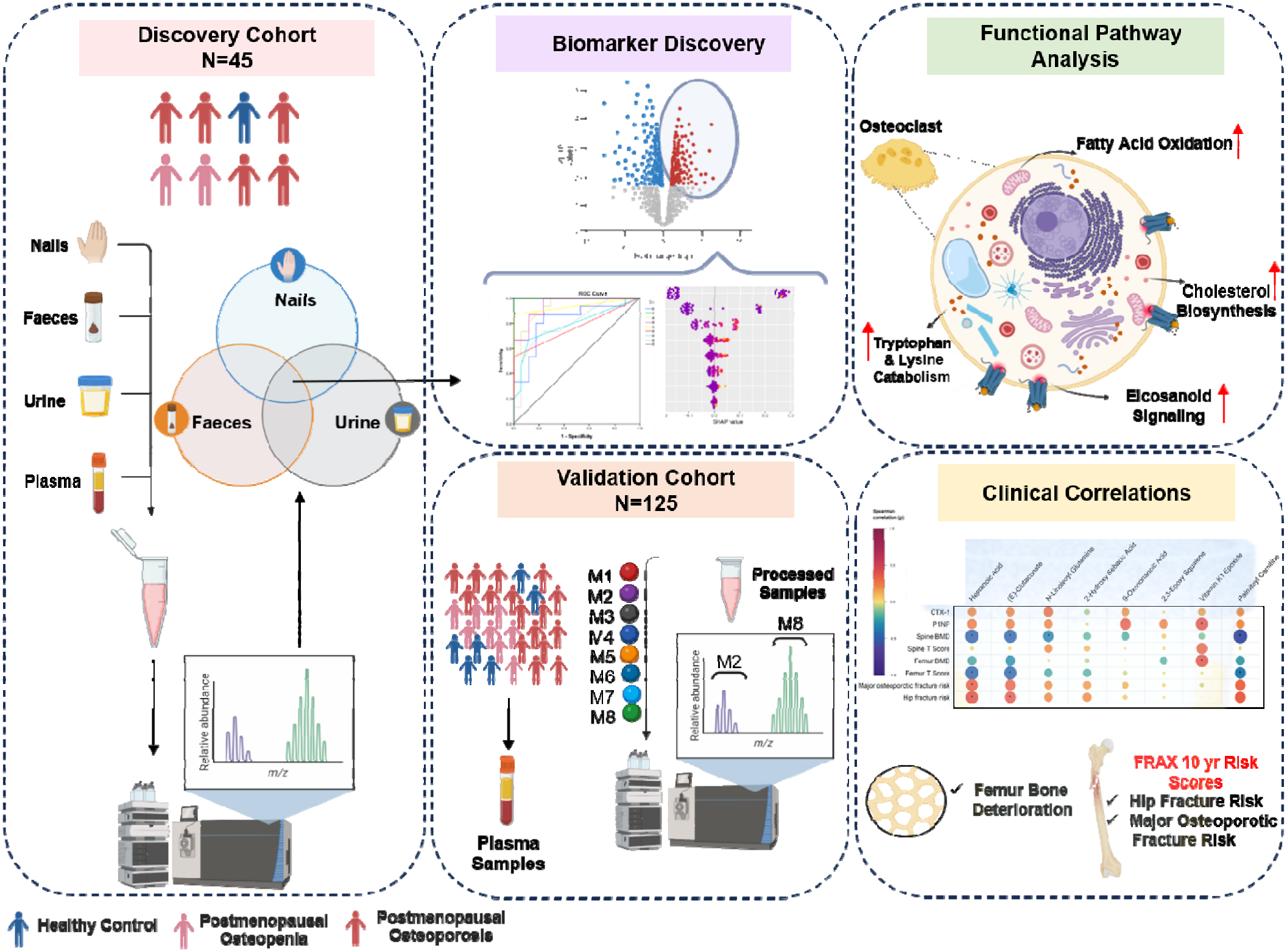

## 1.0 Introduction

Postmenopausal Osteoporosis (PMO) is a silently growing epidemic worldwide. As per International Osteoporosis Foundation (IOF), one in three women suffer from osteoporosis globally^1,2^. In India, women above 50 years of age comprise nearly 37% population as osteoporotic and about 44% have postmenopausal osteopenia^3–5^. Alarmingly, as per (IOF), women aged over 45 years spent more hospital days due to osteoporosis related complications as compared to any other non-communicable disease ranging from diabetes, myocardial infarction and breast cancer ^6^. Other prospective studies underscored the frequent occurrence of this pathology in women and men following its rise in later years of life^7,8^.

The etiology of postmenopausal osteoporosis is not marked by any abnormal biological event, rather it gets instigated by absence of estrogen, a female hormone which upon its cessation at menopause modulates bone remodeling. It progressively skews the bone remodelling mechanism towards elevated osteoclasts activity with reduced osteoblasts functionality causing enhanced bone resorption resulting in poor bone mineral density^9–11^. This bone remodelling phenomenon leads to deteriorated trabecular and cortical bones measured in terms of bone mineral density (BMD) with ultimately enhanced fracture risk ^12–16^.

The clinical diagnosis of postmenopausal osteoporosis is solely dependent on Dual-energy X-ray absorptiometry (DXA) which is a radiation-based diagnostic tool that quantifies BMD. Clinically, T score system is globally used for stratification of PMO women. T score ≥1.0 is categorized as normal bone density; T score from -1.0 to ≤ 2.5 as well as T scores ≤2.5 are categorized as osteopenia (OPn) and osteoporosis (OP) respectively. The common sites for evaluating T scores are vertebral bone and femur bones. DXA scores are a gold standard and are widely accepted to diagnose poor bone density^17,18^.

But there is a caveat to it. DXA as a standard diagnostic tool is a crude method to estimate future fractures. This is because it does not account for other anthropological data such as geography, diet, steroid intake, etc. which have recently been reported to modulate bone health ^19–23^. Moreover, DXA is relatively an expensive diagnostic tool. Considering nations like India, the number of DXA machines per capita fall way below the actual burden of the disease^24,25^. As per reports, less than one machine per million population reflects such an under-resourced situation ^26,27^. Affordability and radiation exposure risk are additional limitations. Furthermore, Fracture Risk Assessment Tool (FRAX) scores are the only measurements to predict future fractures but their fracture predictive accuracy is still underestimated (https://frax.shef.ac.uk/FRAX/) ^28,29^. Thus, there is a need to identify a biological marker which could effectively predict current bone health status along with future fracture risk^30^.

In the past decade, researchers had extensively employed metabolomics approach to delineate metabolic shifts which could diagnose PMO with high sensitivity and specificity^31–34^. However, the data indicates lack of coherence and poor patient stratification. Osteopenic population is larger than the osteoporotic population and more susceptible to progressive bone deterioration^35–37^. According to an Indian report, osteopenia was highly prevalent in 18-59 years of age group whereas osteoporosis was predominantly found in older females (>59years of age) ^38^. This is because the metabolic dynamics in osteopenia are significantly different from osteoporosis^39^. But many biomarkers based clinical studies lack this distinction^40,41^. Furthermore, fewer reports have correlated the differentially modulated metabolites with the risk of fractures^42,43^.

Majority of clinical studies have utilized invasive biological samples such as serum/plasma to identify metabolic predictors of PMO. But, the potential of non-invasive biological samples such as urine, saliva, sweat, nails are still exploratory. Moreover, integration of multiple non-invasive biological samples provides an extensive understanding of metabolically rewired landscape that spans across different organs.

Collectively, these challenges underscore the urgent need for novel, safe, sensitive, reliable, and non-invasive diagnostic approaches for PMO. Against this backdrop, the present pilot study aimed to identify sensitive and robust metabolic biomarkers with the potential to facilitate timely detection, monitor disease progression monitoring, and to improve future fracture risk prediction. We utilized metabolomics to identify the differential metabolites and subsequently analysed their diagnostic potential using machine learning approach.

## 2.0 Results

### 2.1. Demographic profile

In this pilot study, 170 postmenopausal participants were divided into the discovery cohort (n=45; OPn=16, OP=17) and validation cohort (n=125; OPn=41, OP=64) and were compared with healthy controls (discovery cohort, n=12; validation cohort, n=20). The demographic profiles of the two cohorts were comparable (**Suppl. Table 1**). Impaired bone remodelling significantly causes systemic metabolic rewiring. Therefore, an untargeted metabolic analysis was conducted in non-invasive (nails, faeces, and urine) biological samples as well as invasive plasma samples to characterize the metabolic landscape in patients with OPn and OP.

### 2.2 Untargeted metabolomics analysis of Nails in PMO and Healthy controls

To investigate changes in metabolome of PMO and healthy controls, nail samples were collected as per the study design (**Fig. 1 a**) and processed as mentioned before. A partial least squares discriminant analysis (PLS-DA) clearly segregated OP from OPn and healthy controls (**Fig. 1 b**). 54 metabolites showed upregulation between OP patients and healthy controls, and they were linked to histidine metabolism, carnitine metabolism, cholesterol biosynthesis pathway and SLC (Solute Carrier protein) mediated transmembrane transport (FC>1.5; p*<*0.05), while 64 metabolites which were downregulated were linked to glutathione metabolism, regulation of TCA (Tricarboxylic Acid) cycle and Foxo (Forkhead box O) mediated transcription (FC<1.5; p*<*0.05).

**Figure 1:**
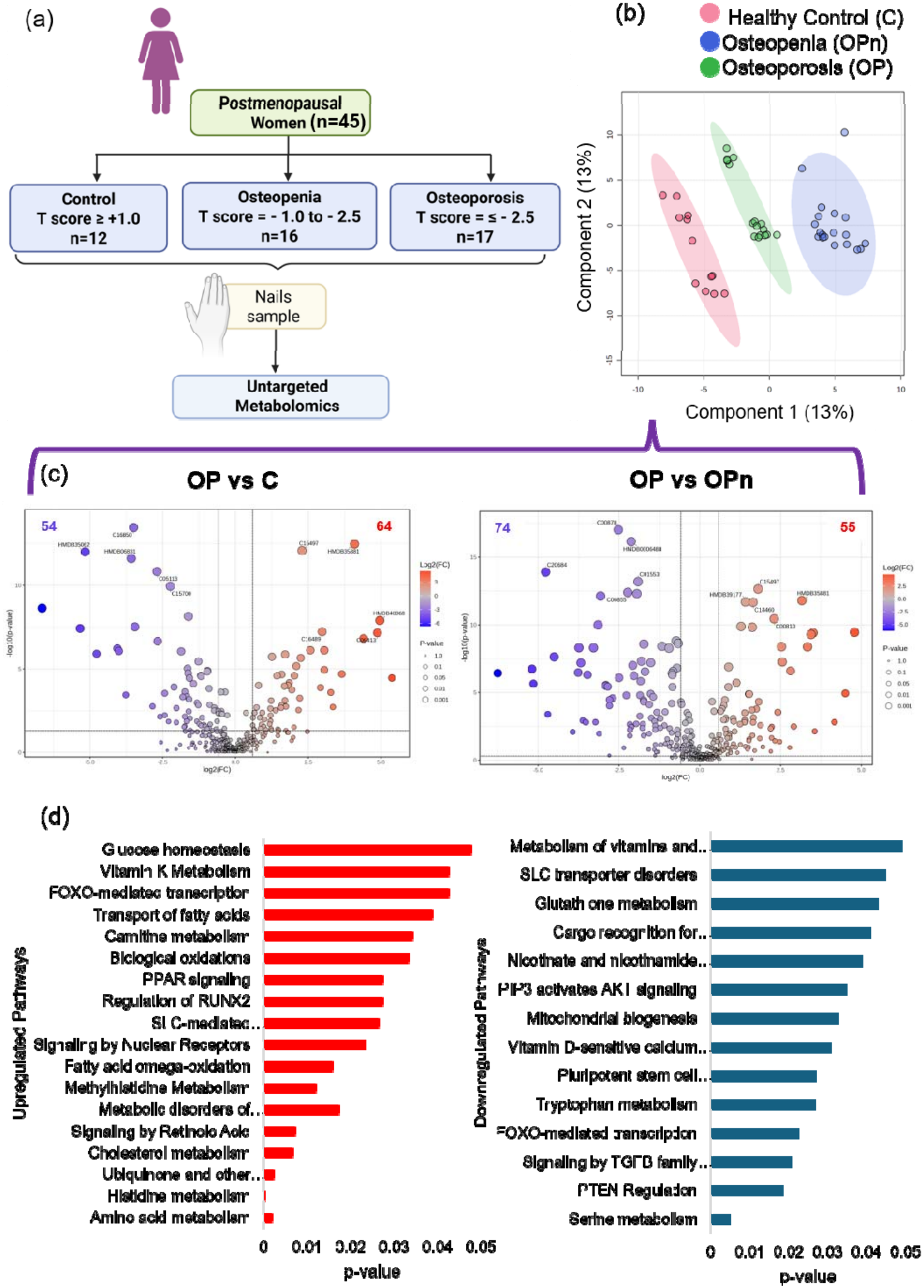
Nails differential metabolomic profile in postmenopausal Osteopenia or postmenopausal Osteoporosis. (a) Study design for nail samples. Flowchart showing comparative groups (control, OPn and OP) (n=defined for each group) for metabolome analysis. (b) PLS-DA plot demonstrating data distribution between control, OPn and OP group, (c) volcano plot and (d) Significantly upregulated and downregulated pathways in OP with respect to controls and OPn patients together.

Nails metabolomic profile revealed 55 metabolites as upregulated which were linked to cholesterol metabolism, fatty acid omega oxidation, Runx2 (Runt-related transcription factor 2) activity regulation, vitamin K metabolism, ubiquinone and other terpenoid-quinone biosynthesis (FC>1.5; p*<*0.05). On the other hand, when OP patients’ profile was compared to OPn patients, the downregulated 74 metabolites were linked to glycerophospholipid metabolism, nicotinate & nicotinamide metabolism (FC<1.5; p*<*0.05; **Fig. 1 c** & **Suppl. Fig. 1**).

Overall, when metabolic profile of OP patients was compared to that of both healthy controls and OPn patients, the top upregulated pathways were related to carnitine dependent fatty acid oxidation, vitamin K metabolism and cholesterol biosynthesis whereas top downregulated pathways were related to TGFβ (Transforming Growth Factor β) signaling, tryptophan metabolism, glutathione metabolism and PTEN (Phosphatase and Tensin homolog) regulation (FC <1.5; p<0.05) (**Fig. 1 d**).

### 2.3. Untargeted metabolomics analysis of Faeces in PMO and healthy controls

Faeces as a biological sample represents a chronic systemic dysregulated pattern. Therefore, to investigate changes in metabolome of PMO and healthy controls, faecal samples were collected as per study design (**Fig. 2 a**) and processed as mentioned above. A partial least squares discriminant analysis (PLS-DA) clearly segregated OP from the OPn and healthy controls (**Fig. 2 b**).

**Figure 2:**
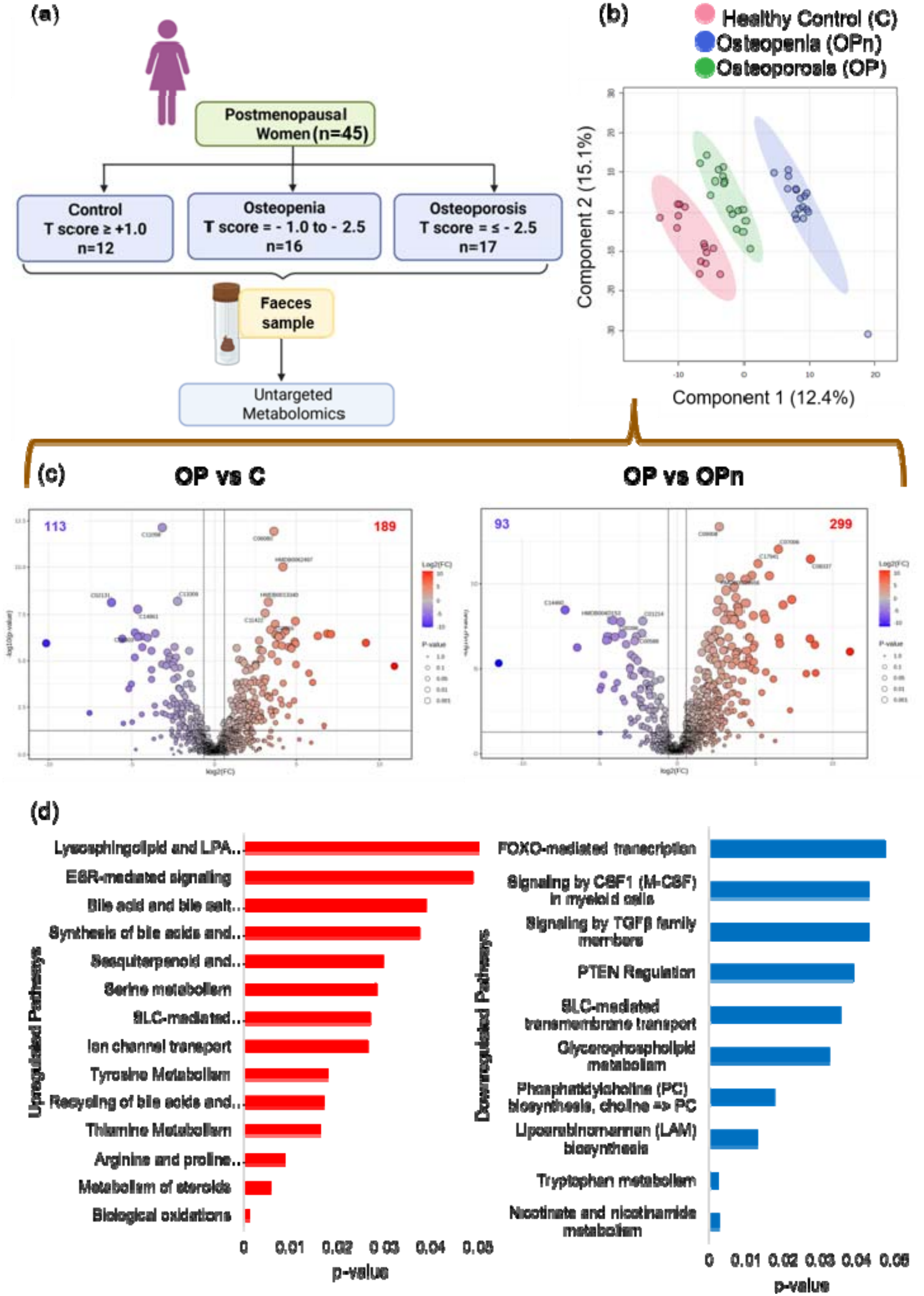
Faeces differential metabolomic profile in postmenopausal Osteopenia or postmenopausal Osteoporosis. (a) Study design for faeces samples: Flowchart showing comparative groups (control, OPn and OP) (n = defined for each group) for metabolome analysis. (b) PLS-DA plot demonstrating data distribution between control, OPn and OP group, (c) volcano plot and (d) Significantly upregulated and downregulated pathways in OP with respect to controls and OPn patients together.

Faecal metabolomic profile comparison between OP and OPn patients revealed 299 metabolites as upregulated which were linked to osteoblast signaling, sesquiterpenoid & triterpenoid biosynthesis and steroid metabolism (FC>1.5, p *<*0.05) while 93 downregulated metabolites were linked to TGFβ signaling, acetylcholine synthesis, tryptophan metabolism and PTEN regulation (FC <1.5; p *<*0.05). Further, when OP patients’ metabolic profile was compared with healthy controls, 189 metabolites were upregulated which were associated to mevalonate pathway, steroid and cholesterol biosynthesis and vitamin K metabolism (FC>1.5, p *<*0.05) while the decreased 113 metabolites were linked to AKT (Protein Kinase B) signaling, Wnt (Wingless-related integration site) signaling, propionyl-CoA catabolism, TCA cycle, tryptophan metabolism and vitamin D metabolism (FC <1.5; p *<*0.05; **Fig. 2 c** & **Suppl. Fig. 1**).

Overall, when metabolic profile of OP patients was compared to that of both healthy controls and OPn patients, top upregulated pathways were steroid metabolism, thiamine metabolism, amino acid metabolism and osteoblast signaling (FC>1.5; p<0.05) whereas top downregulated pathways were related to nicotine and nicotinamide metabolism, glycerophospholipid metabolism, and SLC transporter mediated signaling (FC <1.5; p<0.05, **Fig. 2 d**).

### 2.4. Untargeted metabolomics analysis of Urine in PMO and healthy controls

As urine’s metabolic profile represents acute systemic dysregulated patterns. Therefore, to investigate changes in metabolome of PMO and healthy controls, urine samples were collected as per the study design (**Fig. 3 a**) and processed as mentioned above. A partial least squares discriminant analysis (PLS-DA) clearly segregated OP from the OPn and healthy controls’ profiles (**Fig. 3 b**).

**Figure 3:**
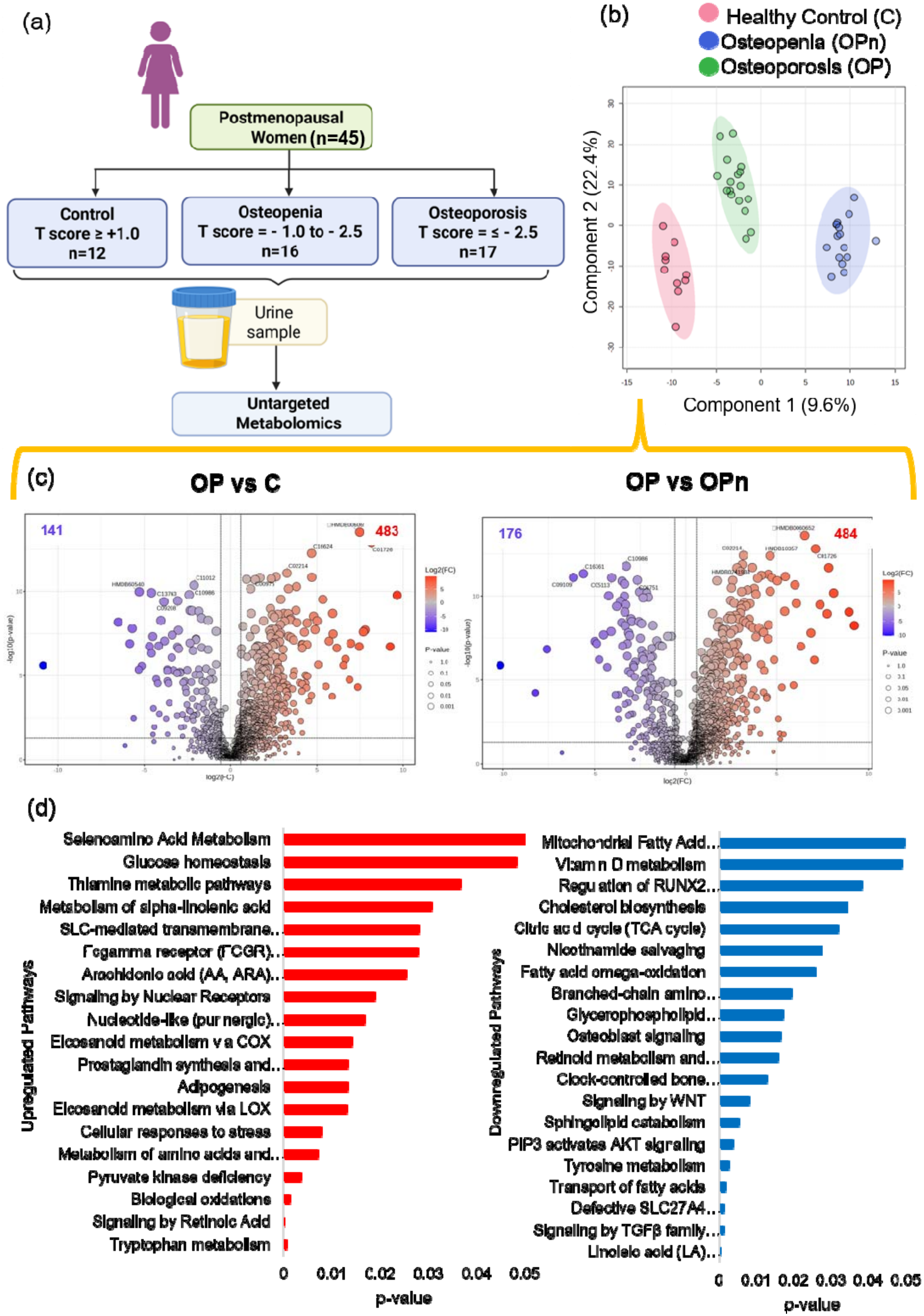
Urine differential metabolomic profile in postmenopausal Osteopenia or postmenopausal Osteoporosis. (a) Study design for urine samples: Flowchart showing comparative groups (control, OPn and OP) (n = defined for each group) for metabolome analysis. (b) PLS-DA plot demonstrating data distribution between control, OPn and OP group, (c) volcano plot and (d) Significantly upregulated and downregulated pathways in OP with respect to controls and OPn patients together.

A total of 483 metabolites showed upregulation between OP patients and healthy control in urine samples. Metabolites were linked to methionine *de novo* & salvage pathways, selenoamino acid metabolism, pyrimidine metabolism and retinoic acid signaling (FC>1.5, p *<*0.05) while 141 metabolites which were downregulated were linked to AKT signaling, TGFβ signaling, FCεRI (Fc epsilon receptor I) mediated Ca^+2^ mobilization, ETC (Electron Transport Chain) pathway, osteoblast signaling, branched chain amino acid catabolism, and Runx2 signaling among others (FC<1.5, p *<*0.05).

Urine metabolomic profile of OP patients’ comparison with OPn patients’ profile, 484 metabolites as upregulated and were linked to tryptophan metabolism, retinoic acid signaling, eicosanoic & prostaglandin pathway (FC>1.5; p *<*0.05) while the downregulated 176 metabolites were linked to fatty acid transport, phospholipid biosynthesis and its metabolism (FC<1.5; p *<*0.05; **Fig. 3 c** & **Suppl. Fig. 1**).

Overall, when metabolic profile of OP patients was compared to that of both healthy controls and OPn patients, top upregulated pathways were tryptophan metabolism, retinoic acid biosynthesis, eicosanoid and arachidonic acid signaling (FC >1.5; <0.05) whereas top downregulated pathways were related to sphingolipid catabolism, vitamin D metabolism, linoleic acid metabolism and Wnt signaling (FC<1.5; p<0.05, **Fig. 3 d**).

### 2.5. Metabolomic analysis highlights shared metabolic alterations in PMO

In a 3-way venn diagram corresponding to three non-invasive biological samples, a total of 09 metabolites were upregulated in OP patients in comparison to healthy controls and 10 metabolites were found to be upregulated in OP patients when compared with OPn patients (**Fig. 4 a**). OP patients and healthy controls did not share downregulated metabolites whereas only 01 metabolite was commonly downregulated in all the three matrices between OP and OPn patients (**Suppl. Fig. 2**).

**Figure 4:**
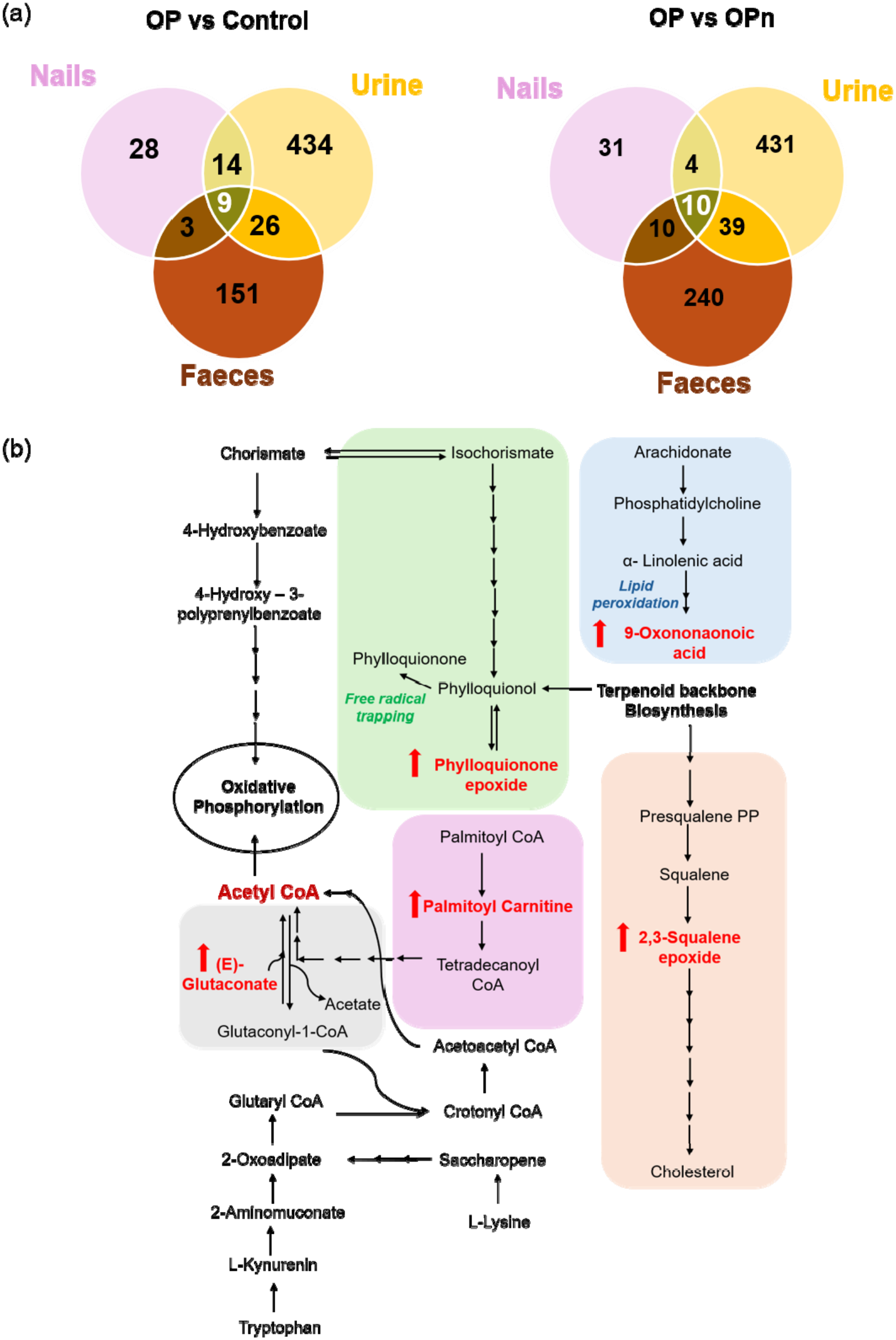
Comparison between different non-invasive biological samples for differential metabolomic profiling: (a) Venn diagram showing differentially upregulated metabolites distribution in OP patients vs controls (left panel) and OP vs OPn patients (right panel). (b) Schematic diagram showing the common upregulated metabolites with their respective KEGG biochemical pathways.

Interestingly, out of these above-mentioned upregulated metabolites, eight metabolites relevant to bone pathophysiology were shared by all non-invasive matrices (nails, faeces and urine) among postmenopausal osteoporosis, osteopenia, and healthy control groups. (FC>1.5, p<0.05, **Table 1**).

**Table 1:**
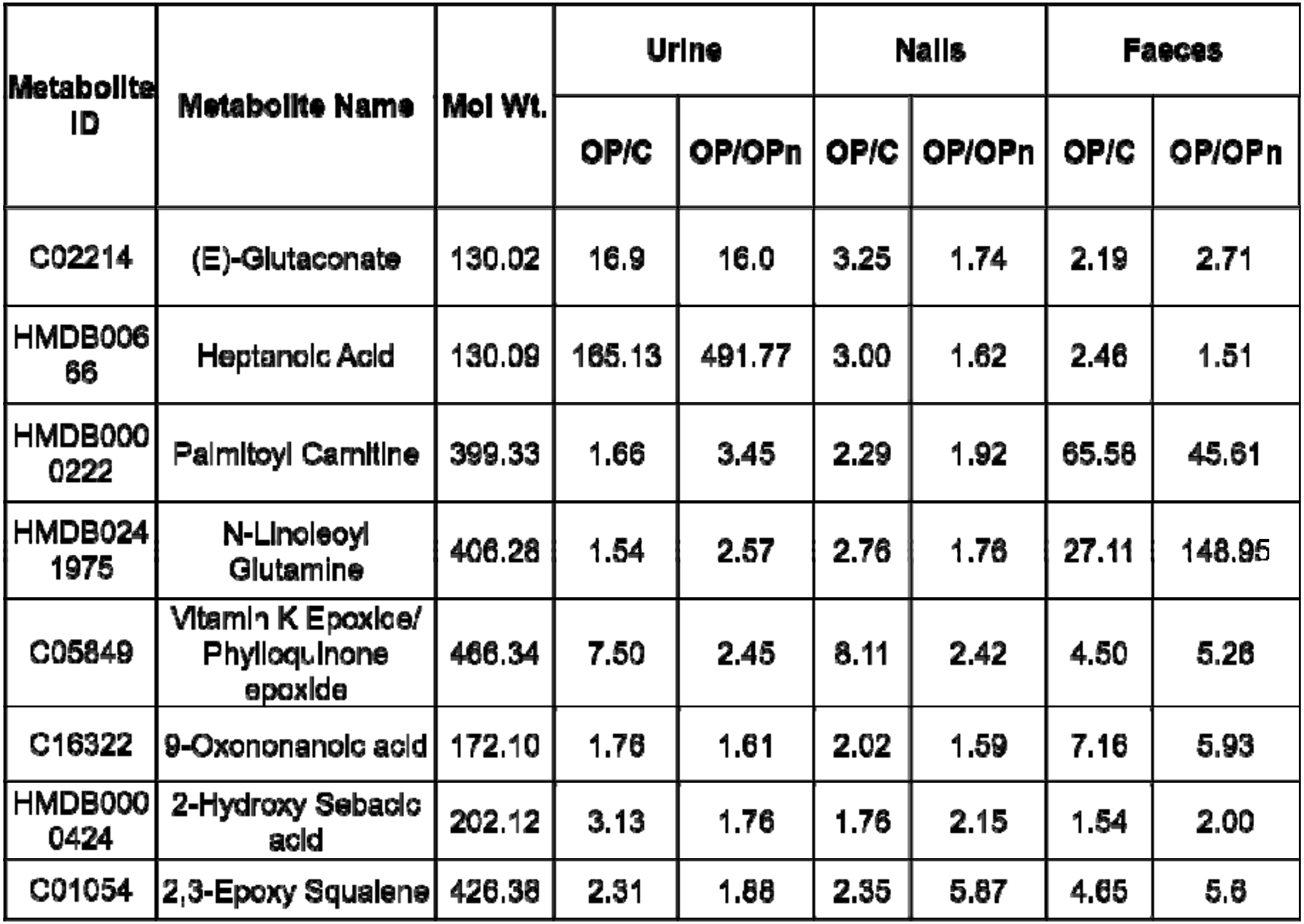
Differentially elevated metabolites identified exclusively in post-menopausal osteoporosis patients in different non-invasive matrices.

| **Metabolite ID** | **Metabolite Name** | **Mol Wt.** | **Urine** |  | **Nails** |  | **Faeces** |  |
|  |  |  | **OP/C** | **OP/OPn** | **OP/C** | **OP/OPn** | **OP/C** | **OP/OPn** |
|---|---|---|---|---|---|---|---|---|
| C02214 | (E)-Glutaconate | 130.02 | 16.9 | 16.0 | 3.25 | 1.74 | 2.19 | 2.71 |
| HMDB00666 | Heptanoic Acid | 130.09 | 165.13 | 491.77 | 3.00 | 1.62 | 2.46 | 1.51 |
| HMDB0000222 | Palmitoyl Carnitine | 399.33 | 1.66 | 3.45 | 2.29 | 1.92 | 65.58 | 45.61 |
| HMDB0241975 | N-Linoleoyl Glutamine | 406.28 | 1.54 | 2.57 | 2.76 | 1.76 | 27.11 | 148.95 |
| C05849 | Vitamin K Epoxide/ Phylloquinone epoxide | 466.34 | 7.50 | 2.45 | 8.11 | 2.42 | 4.50 | 5.26 |
| C16322 | 9-Oxononanoic acid | 172.10 | 1.76 | 1.61 | 2.02 | 1.59 | 7.16 | 5.93 |
| HMDB0000424 | 2-Hydroxy Sebacic acid | 202.12 | 3.13 | 1.76 | 1.76 | 2.15 | 1.54 | 2.00 |
| C01054 | 2,3-Epoxy Squalene | 426.38 | 2.31 | 1.88 | 2.35 | 5.87 | 4.65 | 5.6 |

These metabolites corresponded to sesquiterpenoid and triterpenoid biosynthesis, ubiquinone and other terpenoid-quinone biosynthesis, cholesterol metabolism, fatty acid omega-oxidation, carnitine metabolism, eicosanoid metabolism via lipooxygenases (LOX), eicosanoid metabolism via cyclooxygenases (COX), arachidonic acid (AA, ARA) oxylipin metabolism, tryptophan metabolism and kynurenine pathway (hits>2; p≤ 0.07, **Fig. 4 b**).

### 2.6. Validation of identified metabolites in Plasma samples of PMO patients

The pre-identified eight metabolites were validated in postmenopausal group (n =125) comprising of control, postmenopausal osteopenic, and postmenopausal osteoporosis patients.

In OP patients, 2-hydroxy sebacic acid, 2,3-epoxysqualene, 9-oxononanoic acid, (E)-glutaconate, heptanoic acid, N-linoleoyl glutamine and palmitoyl carnitine were observed to be significantly upregulated as compared to healthy controls. Whereas, 2,3-epoxysqualene, 9-oxononanoic acid, heptanoic acid, and palmitoyl carnitine were observed to be significantly upregulated in OP patients as compared to OPn patients. However, plasma Vitamin K1-epoxide levels remained unmodulated (**Fig. 5**). Thus, of the eight identified metabolites, seven showed consistent expression patterns in the validation cohort, supporting their potential for further biomarker validation and assessment of clinical utility. In this study, subsequent analysis was performed on all eight metabolites.

**Figure 5:**
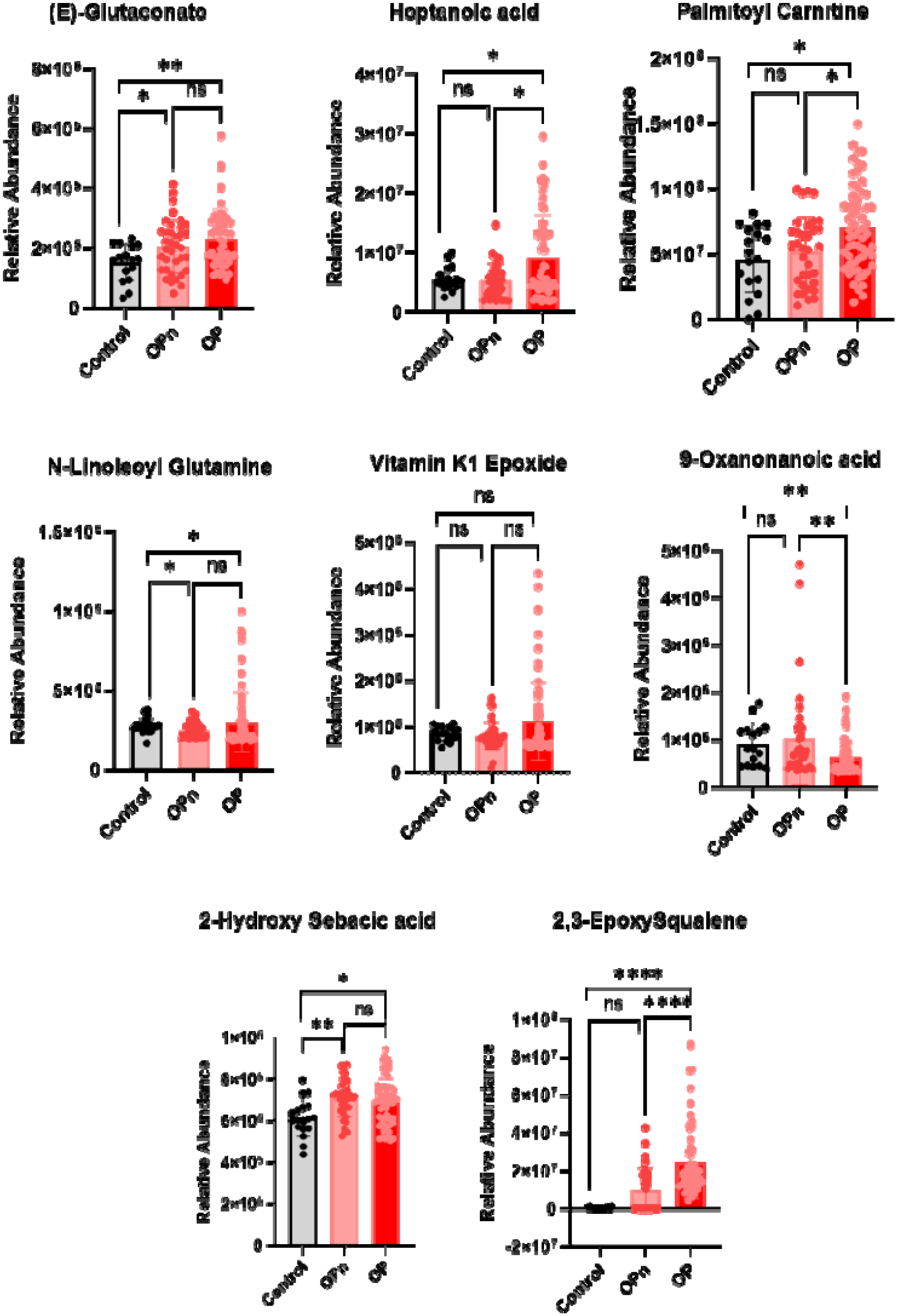
Relative abundance of 08 metabolites in plasma of validation group. Healthy **c**ontrol=20, OPn=41, OP=64. Mann U-Whitney and unpaired two-tailed student t-test statistical analysis was used *p<0.05, **** p<0.001, ns-non significant.

### 2.7. Urine is the strongest predictor of PMO across all the matrices

The panel of eight pre-identified shared metabolites were used to assess the probability of detection of postmenopausal osteoporosis in each type of biological sample viz nails, faeces urine and plasma in the discovery cohort. Urine displayed highest detection probability for OP when compared with other matrices. Further, the diagnostic probability of each matrix was examined against clinically used spine and femur T scores determines from DXA as well as FRAX scores comprising 10 years probability of hip fractures and major osteoporotic fracture risks. Interestingly, urinary panel of eight key metabolites was observed to be the most sensitive and specific for detection of OP with AUC=1.0 as compared to that of DXA spine T score (AUC=0.93) with a detection probability of 78% and 80% for hip fracture risk and major osteoporotic fracture risk respectively (**Fig. 6 a**).

**Figure 6:**
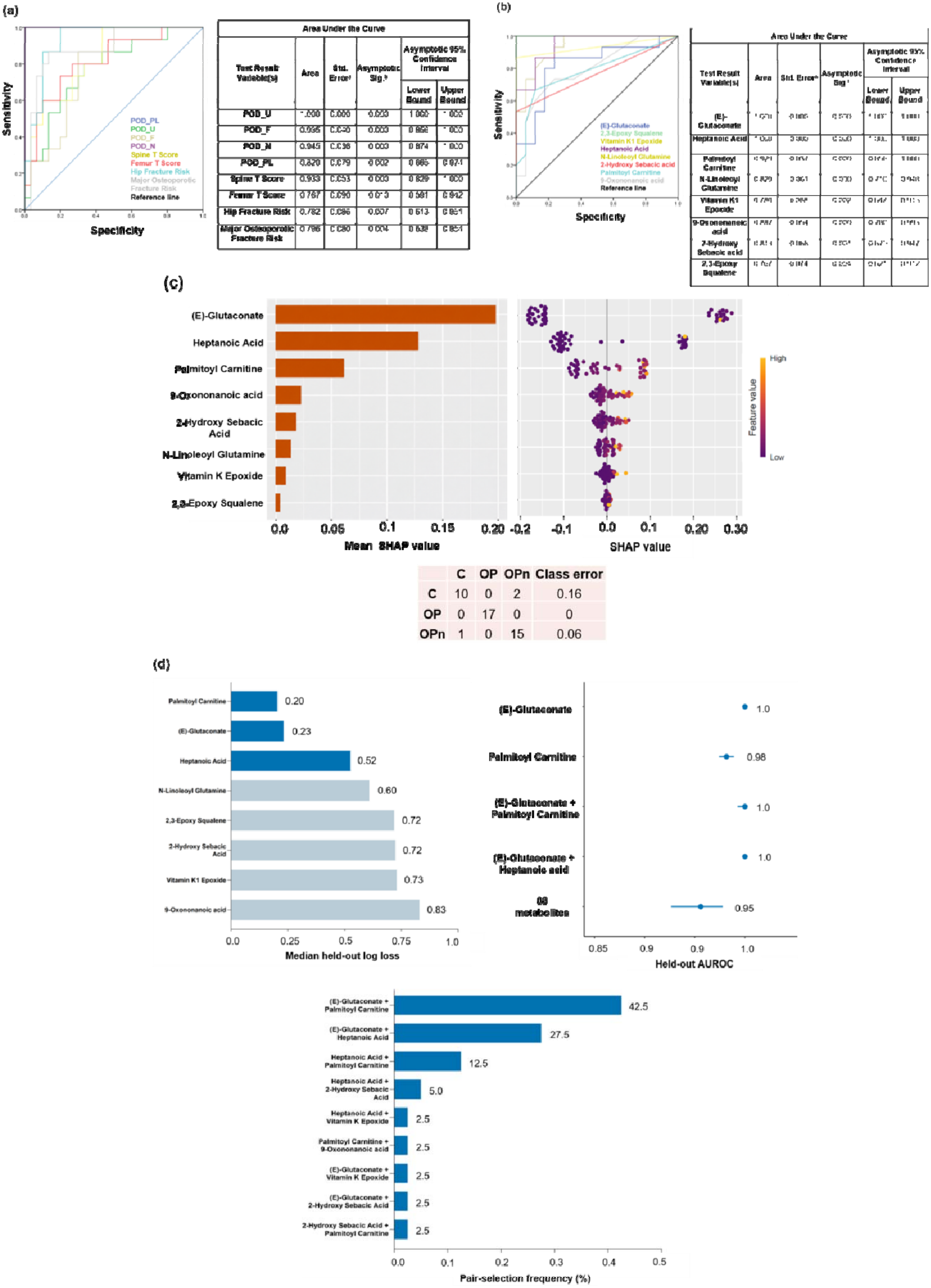
AUROC analysis for best matrix identification. (a) Multivariate AUROC analysis against severity indices (Spine T score, Femur T score, 10 years probability of hip fracture risk & major osteoporotic fracture risk) and POD (urine, nails, feces, plasma) (p<0.01). (b) Multivariate AUROC for urinary metabolites. POD-probability of detection) (p<0.01). **Urinary 08 metabolites used for feature sorting by SHAP.** (c) Attributes of the features in the predictive model. Each line represents a metabolite feature; each plot represents a sample. Permutation importance of the metabolite features according to the mean SHAP value. **Pre-identified 08 metabolites used for exploratory discrimination between OPn & OP using ridge-penalized binary logistic regression.** (d) Individual metabolite performance. Fixed metabolite panels: Points: medians; whiskers: min– max across CV repeats, not confidence intervals. Metabolite pair selection stability: 28 pairs searched within training data;40 overlapping outer folds.

Further, among this panel of eight metabolites in urine which held the highest sensitivity and specificity as a diagnostic biomarker were evaluated. AUROC analysis revealed (E)-glutaconate and heptanoic acid as top discriminants with AUC=1.0 followed by palmitoyl carnitine (AUC=0.93), 9-oxononanoic acid (AUC=0.89), N-linoleoyl glutamine (AUC=0.83) and 2,3-epoxy squalene (AUC= 0.77) (**Fig. 6 b**).

Additionally, to evaluate the shortlisted panel of metabolites with highest discriminatory potential between OPn and OP patients. Machine learning approach comprising SHAP analysis and ridge-penalized logistic regression were applied to urinary metabolites. SHAP analysis verified that urinary (E)-glutaconate, heptanoic acid predicted PMO strongly with mean SHAP values of 0.2 and 0.12 respectively. Palmitoyl carnitine followed with relatively lower discrimination with mean SHAP value of 0.06 (**Fig. 6 c**).

As per the ridge-penalized logistic regression, repeated nested cross validation identified a small panel comprising of glutaconate, heptanoic acid and palmitoyl carnitine with the highest discriminants out of all the eight metabolites. The three metabolites retained their individual ranks across all ten repeats supporting the ranking stability under different disease categories conditional on their initial screening. Metabolite pairs showed a slightly higher median sensitivity over single metabolites-based selections while complete eight metabolite panel had no performance advantage (**Fig. 6 d**).

### 2.8. Urinary metabolic signatures clinically correlate with PMO associated risk factors

Urinary levels of (E)-glutaconate, heptanoic acid and palmitoyl carnitine were evaluated to estimate prediction of adverse outcomes such as poor spine or femoral neck T scores (DXA based) and FRAX scores. Higher urinary (E)-glutaconate and heptanoic acid abundances were associated with lower femoral neck T scores in the complete cohort of n=45. (E)-glutaconate was associated with a 0.59-unit lower femoral neck T score (95% CI −0.84 to −0.34; BH-adjusted p = 0.00), while heptanoic acid was associated with a 0.46-unit lower femoral neck T score (95% CI −0.74 to −0.18; BH-adjusted p = 0.01) (**Fig. 7 a, b**). Moreover, these associations persisted among patients with osteopenia and osteoporosis (n=33): (E)-glutaconate β = −0.36 (95% CI −0.62 to −0.11; BH-adjusted p = 0.02) and Heptanoic acid β = −0.42 (95% CI −0.66 to −0.18; BH-adjusted p = 0.01) **(Fig. 7 a, b**).

**Figure 7:**
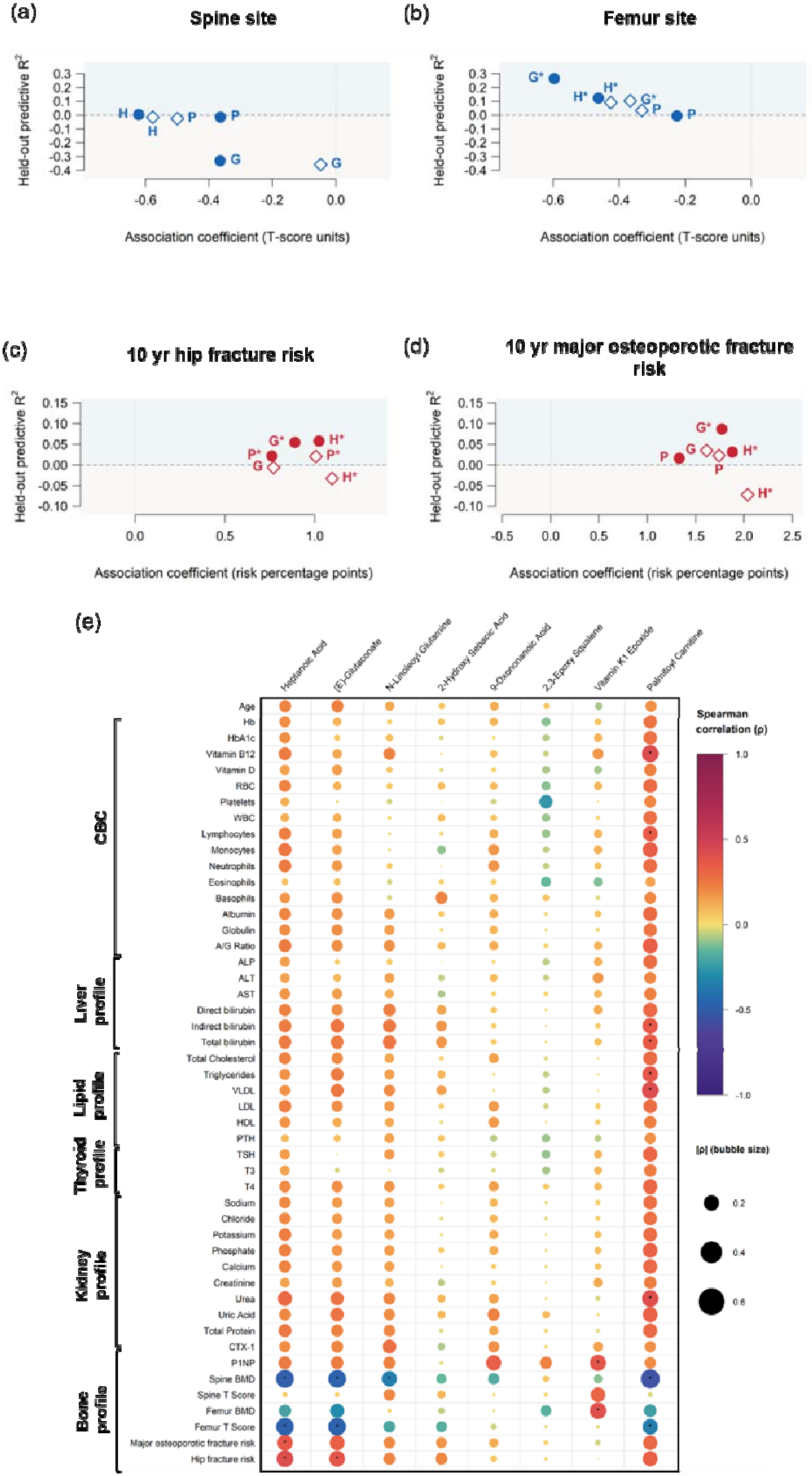
Association assessment of top urinary metabolites. (a) Spine site, (b) Femur site, (c) 10 yr hip fracture risk and (d) 10 yr major osteoporotic fracture risk. * Association FDR < 0.05 for single-metabolite models; coefficients per 1 SD log_2_ abundance. Internal prediction is exploratory. Filled circle: all 45 participants. Open diamond: OPn + OP patients (n = 33) G: (E)-glutaconate, H: Heptanoic acid, P: Palmitoyl carnitine. (e) Clinical correlation of metabolites with different blood and bone parameters. r_s_>0.4; *p>0.05. Blue: negative association. Red: positive association. FDR= False detection rat

Among patients with osteopenia and osteoporosis (n=33), (E)-glutaconate showed predictive R² was 0.10, with MAE of 0.55 and RMSE of 0.73.. (E)-glutaconate demonstrated the strongest single-metabolite predictive performance for femoral neck T score with predictive R^2^. Repeated cross-validation yielded a mean predictive R² of 0.26, MAE of 0.70 and RMSE of 0.86 in the complete cohort (n=45) (**Fig. 7 a, b**). Adding heptanoic acid produced little improvement over glutaconate alone in the complete cohort (n=45) and lower average performance in the disease-only analysis (n=33), supporting further evaluation of (E)-glutaconate as a single metabolite candidate biomarker.

Furthermore, urinary metabolites also showed associations with calculated 10-yr probability of fracture risk. In the complete cohort (n=45), (E)-glutaconate and heptanoic acid were positively associated with both 10-yr probability of hip fracture risk and major osteoporotic fracture risk scores after BH correction. Palmitoyl carnitine was positively associated with hip fracture risk. In the disease-only analysis (n=33), heptanoic acid remained associated with both risks scores, while palmitoyl carnitine was associated with hip fracture risk **(Fig. 7 c, d**). However, predictive performance for both fracture scores and spine T score was limited. Together, these findings identify (E)-glutaconate and heptanoic acid as promising urinary candidates associated strongly with femur skeletal status.

Clinically, urinary (E)-glutaconate, heptanoic acid and palmitoyl carnitine showed a positive correlation with monocytes, neutrophils, A/G ratio and bilirubin levels. Lipid profile comprised of total cholesterol, triglycerides, VLDL (Very Low-Density Lipoprotein), LDL (Low Density Lipoprotein), HDL (High Density Lipoprotein) and the kidney profile including urea, calcium, and total protein. Bone markers such as CTX-1 and P1NP were positively correlated with (E)-glutaconate, heptanoic acid and palmitoyl carnitine. As expected, and deciphered from machine learning analysis; FRAX scores were positively correlated whereas DXA scores were negatively correlated with (E)-glutaconate, heptanoic acid and palmitoyl carnitine (r_s_ >0.4, p<0.05; **Fig.7 e**).

## 3.0 Discussion

Postmenopausal osteoporosis is a consequence of a skewed bone remodelling process^44–46^. Chronic absence of estrogen causes systemic metabolic rewiring resulting in impaired bone remodelling process with increased production of osteoclastogenic metabolites. This supports bone resorption and declines in the osteoblastogenic metabolites thereby reducing bone formation^47–51^. Despite PMO’s persistence and rapidly increasing global incidence, immediate alternatives to heavy reliance on DXA scans remain elusive. Thus, limitations of existing diagnostic approaches, underscores the urgency to develop novel, reliable, non-invasive diagnostic tools for timely detection of PMO.

The current study identified novel non-invasive potential metabolic biomarkers as novel diagnostic metabolic parameters which represents systemic metabolic dysregulation in PMO. Multiple studies have utilized metabolomics as a method to delineate the metabolic rewiring in PMO^31–34,52,53^. However, most of the reports focused on serum and faecal metabolic signatures only. Serum/plasma is a dynamic tissue that just reflects a real time systemic metabolic status of a given pathology. On the other hand, faecal samples primarily reflect gut microbiome associated changes as an indirect association with the aetiology. Additionally, physicochemical properties of metabolites strongly determine their mode of excretion. Thus, the identified faecal endogenous metabolites may not provide a true representation of host associated changes for a chronic disease like PMO. Moreover, studies utilizing different non-invasive biological samples such as urine, nails, saliva, etc. to identify PMO metabolic signatures are critically absent.

Thus, the present study addressed a major concern of selecting appropriate type of biological tissues to identify systemic metabolic perturbations spanning across different non-invasive biological samples for their association with PMO. To pursue this, untargeted metabolomics analyses of non-invasive matched biological matrices such as urine, faeces and nails were utilized to identify uniquely shared metabolites with diagnostic value for predicting PMO. Nails were selected as they serve as temporal and compositional proxies to long bones’ biology such as mineral metabolism and hormone regulation^54,55^. Urine and faeces (as excretory biological samples) were included because these encompass metabolites which have common physicochemical properties, strongly representing the aetiology of PMO in terms of its progression on acute and chronic timelines respectively. Moreover, urine reflects kidney function which directly governs minerals’ regulation in the body while faeces reflect dietary influences and fluctuations in gut microbiome which have been strongly associated with PMO progression^52,56,57^. The shared metabolites were further validated in plasma, represented as invasive biological sample in order to establish their levels as a real time data.

Metabolomic profiles of urine, nails and faeces were significantly altered in PMO patients. The systemic upregulation of various common pathways such as terpenoid backbone biosynthesis pathway, fatty acid oxidation, free radical sequestration and lipid peroxidation, as well as lysine and tryptophan catabolism was observed. Additionally, medium chain fatty acids and fatty acid-amino acids conjugates were observed to be significantly upregulated in all the three non-invasive matrices which are reported to modulate the inflammatory niche of the disease. All the mentioned pathways have been reported to have critical associations with PMO ranging from immunoporotic influences to prostaglandin mediated inflammatory responses^58–62^. Noticeably, amino acid metabolism has been highlighted to be relevant in elevated osteoclastogenic activities in PMO^63^.

Upon integration of upregulated metabolites in all non-invasive matrices, panel of eight metabolites in the urine demonstrated the highest sensitivity and specificity in detecting OP. Firstly, (E)-glutaconate has been implicated with glutaric aciduria and neural disorders^64,65^. However, our study is the first to report (E)-glutaconate to be significantly upregulated in postmenopausal osteoporosis patients as well. Its elevated urinary levels strongly indicated the role of enhanced lysine and tryptophan catabolism in promotion of bone resorption process^66^. Corroborative previous studies have reported ameliorative effects of lysine, tryptophan and other amino acids supplementation in osteoporosis via modulating the gut microbiota^67^. In regards to osteoblast signalling, no direct evidence on effects of (E)-glutaconate exists.

Further, heptanoic acid is a saturated medium chain fatty acid, usually a component of the diet and actively produced by gut resident *Megasphaera* bacteria^68^. It has been reported that saturated fatty acids enhance osteoclast activities^69^. Also, multiple reports have demonstrated heptanoic acid to be altered in Crohn’s disease, inflammatory bowel disease (IBD), chronic kidney disease (CKD), etc.^70,71^. However, its lower levels in CKD have been implicated in higher severity^72^. Heptanoic acid has also been reported to be used as an antagonist of phospholipase A_2_ (PLA_2_), another inflammatory mechanism associated with enhanced osteoclastogenic activity^73,74^. However, no direct functional study has been reported linking heptanoic acid with bone remodelling yet.

Next, palmitoyl carnitine is produced upon catalysis by carnitine palmitoyl transferase 1 (cpt-1) which resides in the outer mitochondrial membrane. This acylcarnitine serves as a shuttle vehicle in mitochondrial β-fatty acid oxidation process^75^. Cpt1 enzyme’s dysregulation is associated in osteoporosis and osteoarthritis^76^. Additionally, palmitoyl carnitine has been implicated in elevation of calcium in cardiomyocytes^77^ and in neurons via mitochondrial fission^78^. It has been observed to induce pro-inflammatory chemokines/cytokines viz. MCP1 (Monocyte Chemoattractant Protein-1), TNFα (Tumor Necrosis Factor α) in ACLF (Acute-on-Chronic Liver Failure) patients as well ^79^.

Further on, N-linoleoyl glutamine which is an example of acyl-amino acid conjugates is enzymatically produced by PM20D1^80,81^. Broadly, these conjugates act as lipid signalling molecules. They have shown inflammatory effects as reported in a myocardial revascularization study^82^. Next metabolite vitamin K1 Epoxide (or phylloquinone epoxide) is formed upon phylloquinol conversion. It is a re-usable product which upon recycling helps in quenching free radical stress^83^. Its elevated levels in urine clearly indicated dysfunctional phylloquinol pathway thereby promoting hyper free radical production. This contrarily leads to lipid peroxidation by formation of 9-oxo nonanoic acid, a member of the metabolites panel. 9-oxo nonanoic acid is produced from peroxidized fatty acids and is reported to stimulate phospholipase A_2_ (PLA_2_) activity which is the key enzyme to initiate arachidonate cascade and eicosanoid production^84,85^. This essentially also contributes to the osteoclastogenic pro-inflammatory niche^86–88^.

Moreover, 2-Hydroxy sebacic acid which is a medium chain fatty acid is produced endogenously. Sebacic acid has been reported to support osteoblast differentiation by promoting alkaline phosphatase activity as well as mineralization^89^. However, its hydroxylated form has not been reported to be associated with osteoporosis yet. Lastly, 2,3-epoxy squalene, which is an intermediate of cholesterol synthesis has been implicated in osteoclast activity enhancement thereby supporting bone resorption^90–92^. It belongs to the same metabolic pathway which the therapeutic bisphosphonates (alendronate/zoledronate) inhibit to starve osteoclasts, forcing them to undergo apoptosis^93,94^.

Upon evaluation of the above discussed metabolites in the validation cohort, all metabolites except vitamin K1 epoxide showed upregulation in plasma samples used as an invasive fourth matrix. Depending on the physiological response of the diseased condition, metabolites may not reflect any differential change in plasma even for as low as 24h^95–97^. Thus, chronic disease etiologies such as PMO may reflect similar physiological conditions w.r.t certain metabolites. Clinical correlations revealed that the monocytes, neutrophils along with liver, lipid and kidney profile serum markers positively correlated with urinary (E)-glutaconate, heptanoic acid and palmitoyl carnitine levels indicative of systemic perturbations associated with PMO’s pathophysiology. Additionally, strong negative correlation with femur neck DXA measurements and positive correlation with the 10-year hip and major osteoporotic fracture risk scores was evident.

Furthermore, machine learning analysis used to sequentially delineate the predictive ability of the identified urinary metabolites for postmenopausal osteoporosis clearly highlighted (E)-glutaconate with highest discrimination capability of followed by heptanoic acid. The risk score association and prediction using urinary metabolites further reiterated the potential of (E)-glutaconate over all other metabolites and combinations thereof.

A major advantage of this study is its multi-matrix assessment design which comprehensively identifies the global metabolic changes. This significantly distinguishes between postmenopausal osteoporosis and postmenopausal osteopenia. However, the study has limitations regarding the unicentric patient recruitment. Additionally, as control, osteopenia and osteoporosis status is defined by a broad range of T score comprising two sites (either spine or femoral neck or both), may not proportionally define the metabolic rewiring at an individual level. This classical disease categorization method may overlook critical metabolic changes which better represent a more nuanced disease status. Thus, the current research reports the first ever strong association of urinary metabolite biomarkers in diagnosing PMO with a promise of point-of-care tests development.

In conclusion, we present novel metabolic candidates from cross matrix metabolome in PMO patients, providing an extensive understanding of metabolic shifts that could significantly distinguish postmenopausal osteoporosis from postmenopausal osteopenia. Our study effectively demonstrated the systemic metabolic changes as a reflection of fracture risk. Thereby, substantiating the robustness of metabolites in predicting 10-year fracture risk probability as well and providing a reliable, non-invasive, sensitive diagnostic tool for PMO.

## 4.0 MATERIALS AND METHODS

### 4.1. Participants and Criteria

170 postmenopausal women participants were recruited from AIIMS, New Delhi. Dual-energy X-ray absorptiometry (DXA) scans were performed on the participants and were categorized into 03 groups: Control postmenopausal women (without osteopenia and osteoporosis) with a T score of <−1.0, postmenopausal women with osteopenia (OPn) (T score between −1.0 to −2.5) and postmenopausal women with osteoporosis (OP) (T score of <−2.5). The exclusion criteria included any co-morbidity, cancer, metabolic or hereditary bone disease, fractures and hormone use in the past one year. The age and sex constituent ratio of the control group matched that of the osteopenia and osteoporosis groups. All samples were stored at –80°C until analysis. All patients signed informed consent forms, and the study was approved by the Ethics Committee of AIIMS, New Delhi (AIIMSA2259).

### 4.2. Discovery cohort

Paired nails, faeces, urine, and plasma samples from 45 postmenopausal participants (n=45; control=12, postmenopausal osteopenia=16 and postmenopausal osteoporosis=17) were collected. These samples were analysed using untargeted metabolomics to identify metabolites that distinguish PMO patients from healthy controls. Differentially expressed metabolites common in all three non-invasive matrices (nails, faeces and urine) were identified using a multi-parametric segregation procedure, incorporating fold change (FC), *p*-values and AUROC (Area Under the Receiver Operating Characteristic) values. The top eight endogenous metabolites relevant to bone biology were selected for further analysis.

### 4.3. Validation cohort

To validate the top eight metabolites, an independent cohort of 125 postmenopausal participants (n=125; control=20, postmenopausal osteopenia=41 and postmenopausal osteoporosis=64) was recruited from AIIMS, New Delhi (AIIMSA2259) to determine the specificity of the identified metabolite as potential biomarkers.

### 4.4. Untargeted metabolomics analyses of Urine, Nails, Faeces and Plasma samples

Untargeted metabolomic analyses of different biological samples were performed using ultra-high-performance liquid chromatography-high-resolution mass spectrometry (UHPLC-HRMS).

#### 4.4.1. Nails

Fingernail clippings were collected from patients and healthy controls using sterilized nail clippers. Fingernails were devoid of nail paints. Blood collection for plasma isolation and collections of nail clippings had same timings. 4 mg of nails clippings were further cleaned and sterilized using 70 % ethanol. Sterilized nails were crushed in 1mL 1X RIPA (Radio Immuno Precipitation Assay) buffer using liquid nitrogen, mortar & pestle. Digested nails were centrifuged at 13000 rpm for 10 min at room temperature. Supernatant was collected and 1 mL 100% acetone was added and the samples were kept in -20 °C overnight for protein precipitation. Samples were centrifuged at 13000 rpm for 10 min at room temperature. Supernatant was collected and processed for untargeted metabolomics.

#### 4.4.2. Faeces

50 mg of faecal samples were digested using 500 µL 1X RIPA buffer. Samples were sonicated for three cycles of 10 s OFF and 10 s ON. The digested samples were centrifuged at 13000 rpm for 10 min room temperature. Supernatant was collected, 1 mL 100% acetone was added and samples were kept in -20 °C overnight for protein precipitation. Samples were centrifuged at 13000 rpm for 10 min at room temperature. Supernatant was collected and processed for untargeted metabolomics.

#### 4.4.3. Urine

200 µL of urine samples were dried under vacuum conditions and processed for untargeted metabolomics.

#### 4.4.4. Plasma

5 mL of blood samples were withdrawn from participants and plasma was separated using blood and Lymphoprep™ (StemCell #18061; 1.077 g/ml) (3:1) density gradient centrifugation at 800 g for 25 min at 0/0 acceleration/deceleration. 200µl of isolated plasma samples were subjected to untargeted metabolomics on healthy controls (n=12 + 20), OPn (n=16 + 41) and OP (*n*=17 + 64) from discovery and validation cohorts using below mentioned protocol.

### 4.5. Untargeted metabolomics sample preparation

An organic phase extraction protocol was used to isolate metabolites from biological samples. Methanol (LC-MS grade) was added to 200 µl of plasma samples in 4:1(v/v) ratio and kept overnight at −20 °C for protein precipitation. These samples were centrifuged at 13,000 rpm for 10 min. The protein pellet was discarded, and the supernatant was isolated, dried under vacuum conditions. Air dried urine, nails, faecal and plasma samples were reconstituted with (90:5:5) 90% water:5% internal standards:5% acetonitrile and then loaded for reverse-phase chromatography in a C18 column (Thermo Scientific™ 25003102130: 3 μm, 2.1 mm, and 100 mm) using an ultra-high-performance liquid chromatographic system followed by high-resolution orbitrap mass spectrometry (HRMS). All the samples were also pooled together and spiked with internal standards (Dinose b: 1mg/mL; MCPA: 1mg/mL; Dimetrazole: 1mg/mL) and external standards (Cholesterol: 0.1mg/mL; Colchicine: 4mg/mL; Imparinine: 2mg/mL; Roxithromycin: 2mg/mL; Amiloride: 1mg/mL; Atropine:2mg/mL) and was analysed in serial dilutions of 1:1,1:2,1:4 and 1:8 for determining analytical reproducibility. Further, Compound Discoverer 3.0 was used to identify metabolite features (ThermoFisher Scientific, Waltham, United States). The features were annotated using mass list, Chemspider, mz Vault, Metabolika and mzCloud™. Identified and annotated features were subjected to log normalization and pareto scaling using a MetaboAnalyst 6.0 (http://metaboanalyst.ca.) server and used to perform partial least square discriminant analysis, volcano plots, and others. The fold change cut off for upregulated metabolites was (FC >1.5) and for downregulated metabolites was (FC<1.5). Pathway enrichment analysis was considered to be significant for metabolites having hits >2 and p ≤ 0.05^98^.

### 4.6. FRAX score calculation

FRAX scores were calculated using opensource FRAX calculator (https://frax.shef.ac.uk/FRAX/). Age, height, weight, Femur T scores along with India, Asia as the geographical location were utilized for calculating FRAX score of each patient. 10-years probability of hip fracture risk and major osteoporotic fracture risk were calculated.

### 4.7. SHAP model analysis

Shapley Additive Explanations (SHAP) analysis was performed in R (v4.6) using the *kernelshap* and *shapviz* packages to interpret the Random Forest model and identify key metabolites contributing to the prediction of OPn and OP. SHAP values were calculated to quantify the contribution of individual metabolites to the predicted probability of OP relative to the OPn prediction. The mean absolute SHAP value was calculated for each metabolite across all samples to assess its overall contribution to model predictions, and metabolites were ranked accordingly.

### 4.8. Multi-metabolite prediction model analysis

The technique used for assessing metabolite-based osteoporosis prediction model was ridge-penalized binary logistic regression using R (v4.6) package *glmnet*. The mixing parameter α was fixed at 0. For urine samples, in each outer cross-validation split, approximately 75 % patients were utilized to train the metabolite model and 25 % were held out for testing. The four-fold outer cross-validation procedure was repeated 10 times. For plasma validation samples, in each outer cross-validation split, approximately 80 % patients were utilized to train the metabolite model and 20 % were held out for testing. The five-fold outer cross-validation procedure was repeated 10 times.

For both urine and plasma models, λ was selected from 25 logarithmically spaced values between 0.001 and 100 using three-fold inner cross-validation, choosing the value that minimized log loss. Panel-selection stability was assessed using the record of how frequently each candidate panel was selected across outer cross-validation splits.

### 4.9. Ordinary least-squares (OLS) linear regression-based metabolites performance assessment

Performance of identified metabolites was evaluated on the prediction of adverse outcomes. The prediction performance of the T-score (spine and femoral neck), FRAX scores (10 yr probability of hip fracture risk and major osteoporotic fracture risk)-associated metabolites was assessed by the proportion of variance explained (measured by R^2^), prediction error (measured by RMSE (Root Mean Squared Error) and Mean Absolute Error (MAE). Results were fitted using OLS linear regression. Benjamini–Hochberg (BH) correction was applied to the regression with two-sided coefficient adjusted p values with FDR (False Discovery Rate) < 0.05^99^. Analyses were performed in the complete cohort of 45 participants and separately in the 33 patients with osteopenia and osteoporosis. Normalized metabolite abundances were log_2_-transformed and standardized. Five fixed models were evaluated: (E)-glutaconate, heptanoic acid and palmitoyl carnitine individually, and (E)-glutaconate combined with either heptanoate or palmitoyl carnitine. Cross-validation spanned 10 repeats and performance was compared with the baseline. The data analyses were performed using R (v4.6) packages, including *stats*, *graphics*, and *base*.

### 4.10. Enzyme-linked Immunosorbent assay

Serum levels of CTX-1 (C-terminal Telopeptide of type I collagen) and P1NP (Procollagen type 1 N-terminal Propeptide) were measured as bone remodelling markers using commercially available ELISA kits, following the manufacturers’ protocols (Elabsciences, China).

### 4.11. Statistical analysis

Results are presented as mean ± standard deviation unless stated otherwise. Statistical analyses were performed using GraphPad Prism (version 9; GraphPad Software Inc., La Jolla, CA, USA) and SPSS (version 20; IBM Co., Armonk, NY, USA). For group comparisons, Mann–Whitney U-test were used for two-group comparisons. Correlations were assessed using a spearman correlation analysis (*r²*>0.4, *p* <0.05, FDR <0.05 were considered significant). Additional statistical assessments included probability of detection (POD) for postmenopausal osteoporosis and multivariate AUROC. Machine learning included SHAP analysis, ridge-penalized binary logistic regression and OLS linear regression.

## Data availability

All data generated or analysed during this study are included in this published article and its supplementary information files. The current study’s data are available from the corresponding author upon reasonable request.

## Acknowledgment

PA and RKS acknowledge the Department of Biotechnology, AIIMS, New Delhi, India, for providing infrastructural facilities. JSM acknowledges the Department of Molecular and Cellular Medicine, Institute of Biliary Sciences, New Delhi for infrastructural facilities.

## Credit authorship contribution statement

**Priyanca Ahlawat:** Writing – review & editing, Writing – original draft, Validation, Methodology, Investigation, Formal analysis, Data curation. **Neha Sharma:** Data analysis and Review, Writing – review & editing. **Pradyumna K. Mishra & Swati Rajput:** ELISA analysis, Writing – review & editing. **Bhavuk Gupta, Vikrant Manhas & Sahil Batra:** Patient recruitment, Writing – review & editing. **Jaswinder Singh Maras:** Writing – review & editing, Validation, Supervision, Resources, Methodology, Investigation, Formal analysis, Data curation, Conceptualization. **Rupesh K. Srivastava:** Writing – review & editing, Writing – original draft, Validation, Supervision, Resources, Project administration, Methodology, Investigation, Funding acquisition, Formal analysis, Data curation, Conceptualization. All authors reviewed the manuscript. All authors contributed to the article and approved the submitted version.

## Declaration of generative AI use

During the drafting of this publication, the authors used AI to help with language refinement, grammar checking, and all content was carefully reviewed and approved by the authors, who bear full responsibility for the final product.

**Send correspondence to:**

**Dr. Rupesh K. Srivastava**

Additional Professor,

*Translational Immunology, Osteoimmunology & Immunoporosis Lab (TIOIL) An ICMR Collaborating Centre of Excellence on Bone Health*

Department of Biotechnology,

All India Institute of Medical Sciences (AIIMS), New Delhi-110029, India

Cell: +91-9179567399

## Supplementary Data

**Supplementary Figure 1:**
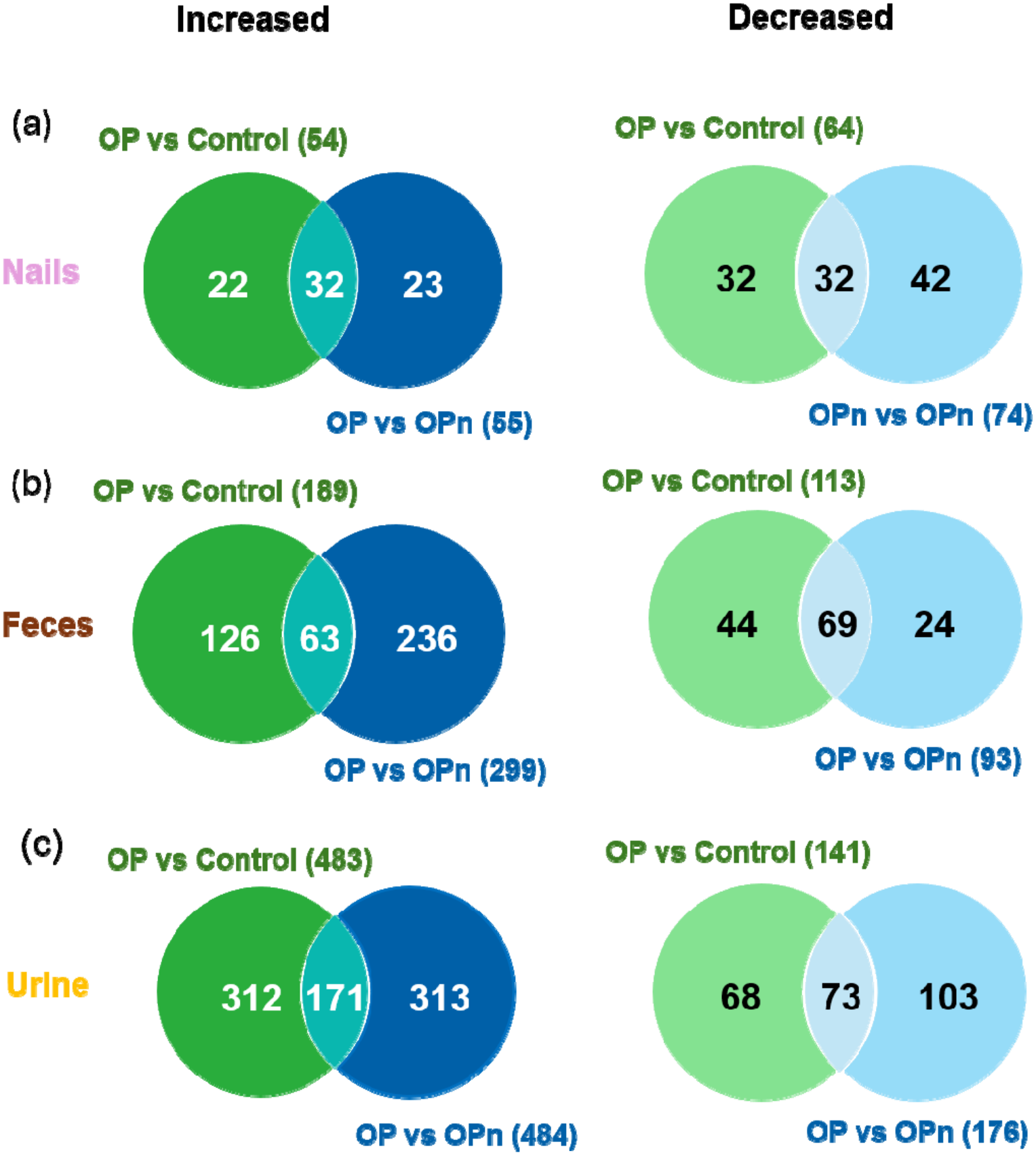
Metabolites altered in postmenopausal osteopenia and postmenopausal osteoporosis in different tissues. (a) Identified metabolites in postmenopausal osteopenia or postmenopausal osteoporosis and control in nails samples: Different 32 metabolites were significantly associated with their increase and decrease in disease conditions compared to control group. (b) Identified metabolites in postmenopausal osteopenia or postmenopausal osteoporosis and control in fecal samples: 63 metabolites were significantly increased whereas 69 metabolites were observed to be commonly decreased in disease conditions. (c) Identified metabolites in postmenopausal osteopenia and postmenopausal osteoporosis and control in urine samples: 171 metabolites were significantly elevated in diseases groups and 73 metabolites were observed to be significantly reduced in disease conditions. Dark color represents increased log_2_FC in disease conditions while faded color represents decreased. FC>1.5 for upregulated and FC<1.5 for downregulated metabolites in disease conditions (p<0.05).

**Supplementary Figure 2:**
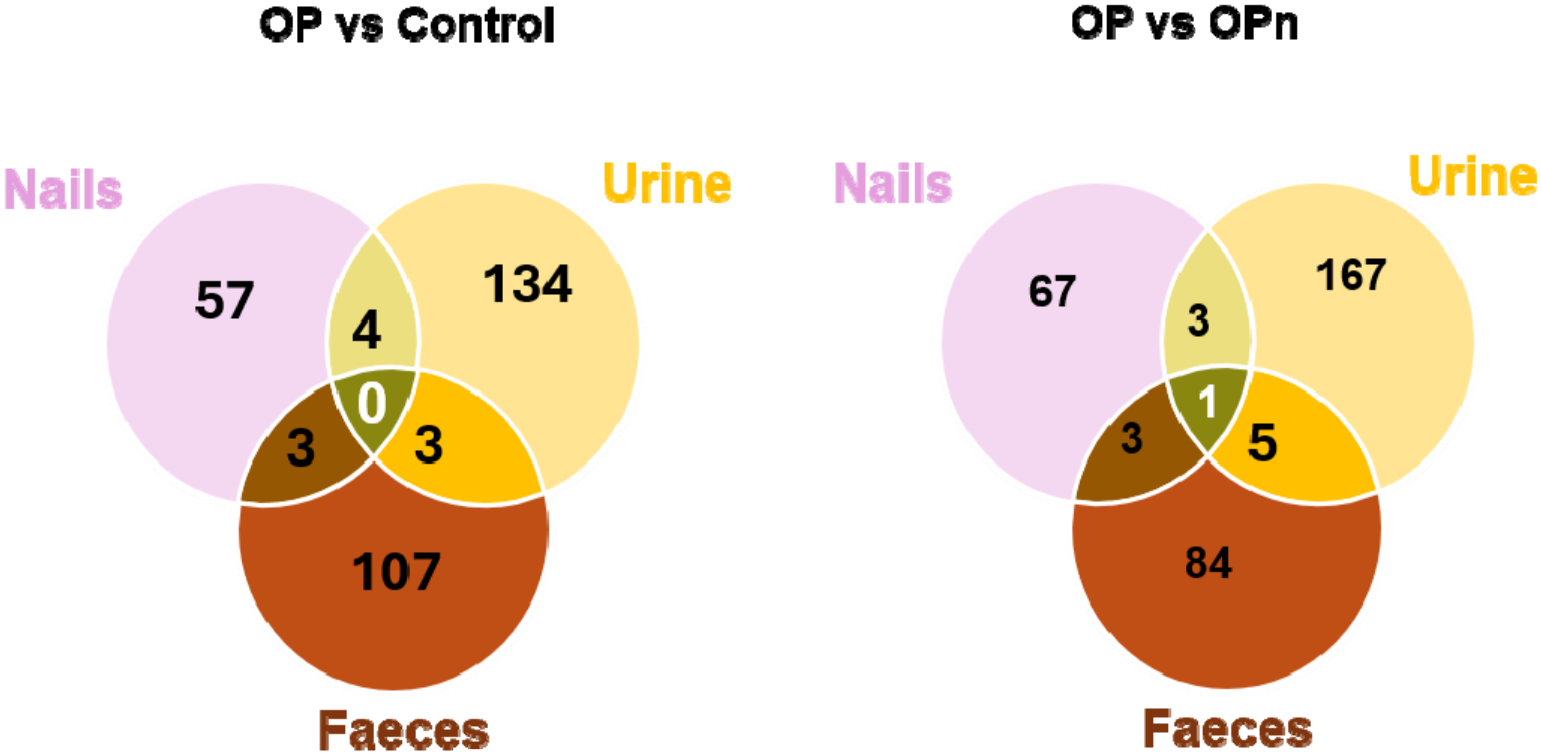
Comparison between different non-invasive biological samples for differential metabolomic profiling. Venn diagram showing differentially downregulated metabolites’ distribution in OP patients vs Controls (left panel) and OP vs OPn patients (right panel). N=45/matrix. FC<1.5; p<0.05.

**Supplementary Table 1:** Demographic profile of the Discovery cohort (HC=12, OPn=16, OP=17) and Validation cohort (HC=20, OPn=41, OP=64) along with complications/risks.

|  | **Discovery Cohort (HC=12, OPn=16, OP=17)** |  |  | **Validation Cohort (HC=20, OPn=41, OP=64)** |  |  |
| **Diagnosis** | **Healthy Control<br>(HC)** | **Postmenopausal Osteopenia<br>(OPn)** | **Postmenopausal Osteoporosis<br>(OP)** | **Healthy Control<br>(HC)** | **Postmenopausal Osteopenia<br>(OPn)** | **Postmenopausal Osteoporosis<br>(OP)** |
|---|---|---|---|---|---|---|
| **No. of participants** | **n=12** | **n=16** | **n=17** | **n=20** | **n=41** | **n=64** |
| **Age (yrs)** | 56.9±7.15 | 54.6±7.17 | 63.94±10.36 | 56.3±9.55 | 59.1±8.6 | 63.57±8.5 |
| **Time since menopause (yrs)** | 6.87±6.62 | 7.68±6.39 | 14.88±9.54 | 5.90±8.53 | 10.7±9.54 | 12.79±10.74 |
| **Bilirubin T (mg/dL)** | 0.37±0.28 | 0.26±0.25 | 0.37±0.21 | 0.42±0.35 | 0.38±0.33 | 0.42±0.26 |
| **ALP (IU/L)** | 92.91±46.45 | 76.93±67.08 | 93.21±47.46 | 80.84±49.77 | 80.77±44.4 | 106.43±38.21 |
| **AST(IU/L)** | 18.80±11.91 | 18.75±14.65 | 26.91±21.91 | 22.08±13.11 | 21.02±16.99 | 23.44±8.21 |
| **ALT(IU/L)** | 18.41±15.32 | 16.31±13.59 | 20.97±21.41 | 24.82±18.18 | 20.89±17.62 | 20.46±9.98 |
| **Total Protein (g/dL)** | 6.31±2.99 | 4.75±3.57 | 6.35±2.44 | 5.57±3.33 | 5.94±3.21 | 7.21±1.82 |
| **A/G ratio** | 1.15±0.75 | 0.97±0.71 | 1.37±0.55 | 1.10±0.67 | 1.50±2.56 | 1.51±1.49 |
| **Hb (g/dL)** | 10.23±4.99 | 8.98±5.41 | 10.97±3.08 | 10.22±4.5 | 9.85±5.0 | 10.68±3.75 |
| **Neutrophil %** | 48.45±24.56 | 42.88±27.26 | 53.05±19.59 | 48.81±22.33 | 47.44±25.07 | 54.04±20.6 |
| **Monocytes %** | 5.63±2.91 | 5.77±3.53 | 6.65±2.76 | 5.04±3.05 | 5.35±3.07 | 6.53±3.02 |
| **Platelet count (10<sup>3</sup>/µL)** | 207.66±145.69 | 200.93±133.37 | 205.05±95.09 | 198.75±112.3 | 197.92±130.5 | 193.15±96.17 |
| **Serum Creatinine (mg/dl)** | 0.56±0.27 | 0.69±1.06 | 0.63±0.27 | 0.60±0.32 | 0.58±0.31 | 0.70±0.26 |
| **Urea (mg/dL)** | 20.00±10.24 | 17.30±13.72 | 30.40±12.83 | 21.54±13.84 | 23.14±13.37 | 25.06±9.69 |
| **Serum Calcium (mM/L)** | 7.85±3.7 | 6.30±4.62 | 8.29±3.13 | 7.54±3.9 | 7.47±3.8 | 8.67±2.45 |
| **Serum Potassium (mM/L)** | 3.93±1.88 | 3.21±2.25 | 4.11±1.64 | 3.86±2.11 | 4.62±6.43 | 4.19±1.29 |
| **Serum Phosphate (mM/L)** | 3.00±1.43 | 2.43±1.72 | 3.33±1.32 | 3.07±1.97 | 3.01±1.71 | 3.37±1.23 |
| **Total Cholesterol (mg/dL)** | 153.50±99.25 | 121.68±90.15 | 157.03±67.7 | 99.35±104.1 | 109.17±99.67 | 127.00±79.97 |
| **Triglycerides (mg/dL)** | 95.16±46.24 | 79.18±66.55 | 103.09±52.42 | 83.60±97.43 | 82.71±86.56 | 110.77±88.38 |
| **Vitamin D (ng/mL)** | 42.09±26.68 | 30.05±30.62 | 33.80 | 38.34 | 39.98 | 33.43 |
| **TSH (µIU/mL)** | 2.85±1.93 | 1.68±1.47 | 2.76±2.49 | 1.07±1.25 | 2.82±4.26 | 2.68±2.64 |
| **PTH (pg/mL)** | 31.25±17.39 | 25.50±18.39 | 40.22±53.64 | 7.43±15.15 | 29.15±22.98 | 147.52±7.79 |
| **Complications/Risks** |  |  |  |  |  |  |
| **CTX-1 (ng/mL)** | 1021.00±530.4 | 1159.00±710.5 | 1157.00±451.1 | 974.66±471.7 | 1244.73±1264.3 | 1073.33±752.68 |
| **P1NP (ng/mL)** | 3407.69±1328.41 | 2992.62±2241.83 | 5299±3952.97 | 3944.03±2218 | 3881.63±1571.96 | 4214.32±1742.05 |
| **Spine T Score** | -0.11±0.77 | -1.23±0.84 | -2.34±2.34 | 0.40 ±1.16 | -1.31±0.12 | -3.12±0.41 |
| **Spine BMD (g/cm<sup>2</sup>)** | 1.03±0.08 | 0.91±0.09 | 0.72±0.12 | 0.99 ±0.36 | 0.79±0.32 | 0.65±0.21 |
| **Femur T score** | -0.4 ±0.52 | -1.54±0.37 | -2.44±0.83 | 0.09±0.75 | -1.4±0.66 | -2.71±0.72 |
| **Femur BMD (g/cm<sup>2</sup>)** | 0.81±0.07 | 0.68±0.06 | 0.62±0.13 | 0.85±0.38 | 0.63±0.25 | 0.50±0.16 |
| **10 yr Hip fracture risk (%)** | 0.20±0.24 | 0.51±0.43 | 3.00±2.56 | 0.27±0.71 | 0.45±0.42 | 2.76±2.84 |
| **10 yr Major osteoporotic fracture risk (%)** | 2.29±1.48 | 2.74±1.66 | 7.41±4.68 | 1.77±1.37 | 2.68±1.72 | 6.39±5.36 |

Hb=Haemoglobin; A/G= Albumin/Globulin ratio; ALT=Alanine Transaminase; ALP=Alkaline Phosphatase; AST=Aspartate Transaminase; TSH=Thyroid Stimulating Hormone; PTH= Parathyroid Hormone; CTX-1= C-terminal Telopeptide of type I collagen; P1NP= Procollagen type 1 N-terminal Propeptide).

